# *In vivo* transcytosis reporter validates protein shuttle transport across the blood-brain barrier

**DOI:** 10.64898/2026.12.08.771314

**Authors:** Virág Kocsis-Jutka, Antoine Rizkallah, Severine Bandinelli, Julia Marrie, Cordula Jany, Jens Niewoehner, Catherine McKenzie, Michael B. Otteneder, Roberto Villaseñor

**Affiliations:** Roche Pharma Research and Early Development (pRED), Roche Innovation Center Basel, Basel, Switzerland; Roche Pharma Research and Early Development (pRED), Roche Innovation Center Munich, Penzberg, Germany

## Abstract

**Background:** Validation of transcytosis across the blood-brain barrier (BBB) requires evidence of brain exposure after peripheral administration *in vivo*. Bioanalytical readouts from tissue homogenates require terminal studies, limit the throughput of new brain shuttle identification and limit the throughput of new brain shuttle identification.

**Methods:** We applied genetic engineering to design a Brain Transcytosis Reporter Assay via In vivo Luminescence (Brain TRAIL). We selectively expressed a split-luciferase (LgBiT) reporter in neurons using a BBB-penetrant capsid and a neuronal-specific promoter. To detect antibody shuttles, we conjugated them with the peptide to complement the split luciferase (HiBiT) and measured luminescence after injection with a brain-penetrant luciferase substrate. We applied Brain TRAIL to characterize shuttle candidates targeting TfR, CD98hc or PODXL.

**Results:** Brain TRAIL showed a dose-dependent increase in luminescence and allowed longitudinal measurements after intravenous injection of a TfR-based antibody shuttle. Brain TRAIL showed no signal for a non-targeting antibody that does not cross the BBB. In contrast, we confirmed that a CD98hc shuttle undergoes transcytosis and is retained in the brain for up to a week after peripheral administration. Finally, we show that an antibody targeting PODXL does not cross the BBB.

**Conclusions:** Brain TRAIL is a non-invasive method to confirm brain exposure and perform longitudinal measurements after peripheral administration *in vivo*. Its application can reduce the number of animals and increase the speed for the discovery and characterization of novel shuttle candidates.

## Introduction

Transport of antibodies across the blood-brain barrier (BBB) is a substantial hurdle for the development of effective therapies for brain disorders. Over the last decade, protein shuttles that use the endogenous transcytosis pathway of the transferrin receptor (TfR) have emerged as a promising strategy to deliver antibodies to the brain parenchyma^1-6^. TfR-based shuttles are now clinically validated, with one FDA-approved medicine^7^ and multiple ongoing clinical trials across indications^8^. Beyond TfR, preclinical studies have identified multiple receptors, including CD98hc^9-11^, IGF1R^12^, and CA-IV^13^, that also mediate antibody transport across the BBB. *In vivo* validation of shuttle transcytosis is now a bottleneck for exploring the optimization space of new receptors, binders and molecular formats.

Preclinical evaluation of a shuttle requires demonstrating brain exposure after peripheral administration. The gold standard in the field is to measure antibody concentration by ELISA in brain homogenates from terminal studies^14,15^. However, bulk tissue analysis cannot distinguish antibodies that truly access the brain parenchyma from those that remain trapped within the vasculature. This can be addressed by depleting the vascular compartment before bioanalytical measurements^16,17^ or by complementing the analysis with immunohistochemistry using vascular markers^18^. All these methods are labor-intensive and increase the time needed to identify a potential shuttle.

Alternative methods that enable non-invasive, longitudinal measurements can reduce both the time and number of animals needed for shuttle characterization. Single-photon emission computed tomography allowed repeated whole-brain imaging of radiolabeled antibodies^19^ but cannot distinguish between tracer localized in the brain vasculature from tracer localized in the parenchyma and requires dedicated infrastructure for radiolabeling and tomography. An alternative approach infers brain exposure from a pharmacological effect. Antibodies fused to neurotensin trigger hypothermia upon binding to its cognate receptor in hypothalamic neurons, giving a precise, repeatable physiological readout of brain parenchymal access in individual animals^20^. However, shuttles identified with this method did not lead to antibody target engagement in an amyloidosis mouse model^21^, indicating that the neurotensin readout does not reliably predict parenchymal delivery of antibodies. To accelerate the *in vivo* discovery and characterization of shuttles, we developed Brain TRAIL (Brain Transcytosis Reporter Assay via In vivo Luminescence). Brain TRAIL relies on the complementation of a neuronally-expressed split-luciferase LgBiT^22^ with an 11-amino acid peptide (HiBiT) conjugated to an antibody shuttle. Here, we validate Brain TRAIL by measuring transport of a well-established shuttle target (TfR), an emerging shuttle target (CD98hc) and a novel receptor candidate (PODXL).

## Materials and Methods

### Animal experiments

BL6 albino mice (B6N-Tyrc-Brd/BrdCrCrl) were obtained from Charles River Laboratories (CRL-I) laboratories and housed in individually ventilated cages (GM500, Tecniplast) in groups of 2–3 per cage, unless instances of aggression between littermates required single housing. Mice had ad libitum access to food and water. Temperature (22°C ± 2°C) and humidity (50 ± 10%) were controlled in housing and experimental rooms, and mice were maintained under a 12 h : 12 h Light : Dark cycle (lights transitioning to off at 6:00 p.m.). All animal experiments were conducted in strict adherence to the Swiss federal ordinance on animal protection and welfare, as well as according to the rules of the Association for Assessment and Accreditation of Laboratory Animal Care International (AAALACi), and with the explicit approval of the local veterinary authorities under animal research permit BS-3318. All experiments reported here were performed in female mice since we did not observe any sex-specific difference in brain expression of nanoluciferase in prior studies.

### rAAV design

The NanoLuc or LgBit-transmembrane bound expressing AAV vector cassettes were fully synthesized and subcloned at GenScript. The synthesized genetic sequence contained the start of the promoter to the CDS stop codon and was subsequently subcloned into an AAV vector backbone containing AAV2 ITRs, WPRE element and human growth hormone PolyA signal. The transgene design from 5’ to 3’: β nicotinic acetylcholine receptor signal peptide fused to LgBit or NanoLuciferase^22^ coding sequence (minus stop codon) followed by a GSSG linker and transmembrane domain from the mouse Neural Cell Adhesion Molecule (NCAM) identified with TMHMM2.0 software ((https://services.healthtech.dtu.dk/services/TMHMM-2.0/) corresponding to amino acids 703-740 (https://www.uniprot.org/uniprotkb/P13595), GSSG linker and either the mRuby3 or eGFP coding sequence. All AAV vectors were packaged into PhP.eB capsid (PMID: 28671695) and produced at Revvity™.

### Intravenous injection of rAAV constructs

Prior to intravenous injection, mice were weighed and the required injection volume was calculated according to body weight. The injection material was prepared at the appropriate concentration and volume for each individual animal. To dilate the tail veins, mice were placed in a warming chamber at 40 °C for 10 min. Each animal was then placed in a restrainer, and the injection material was administered into the tail vein. Mice received either pAAV_AAV2ITR_hsyn_BetaAchRSP_LiBit_NCamTM_ mRuby3_WPRE (AAV PHP.eB-NTBS2) or pAAV_AAV2ITR_hsyn _BetanAchSP_NanoLuc_ NCamTM_mRuby3_WPRE (AAV PHP.eB-NTBS1) as control, both in a dose of 5E+13 vg/kg and a volume of 5 µl/g. After the injection via lateral tail vein, animals were returned to their home cage and monitored.

### Expression of antibodies

Antibodies were expressed as one-armed IgGs using the knob-into-hole technology, with the HiBit peptide (VSGWRLFKKTS) fused to the C-terminus of the hole-Fc via a GGSGG linker, while the knob chain carried the shuttle Fab (anti-mouse TfR or CD98, respectively). Construct cloning, expression and purification were performed by an outsourcing partner. In brief, expression plasmids were transfected into Expi293 cells and supernatants purified by protein A affinity chromatography, ion exchange and size exclusion chromatography. Protein integrity and purity were confirmed by mass spectrometry, analytical size exclusion chromatography and SDS capillary electrophoresis. Finally, binding activity was assessed by SPR analysis on immobilized target proteins.

### Intravenous injection of murine Brainshuttle construct

Mice received either the brainshuttle conjugated HiBiT peptide in a dose of 1, 8 or 15.65 mg/kg, or a sham injection of the formulation buffer (20 mM Histidine, 140 mM NaCl, pH 6.0) as control, each in a volume of 5 µl/g.

### Intraperitoneal injection of luciferase enzyme substrate

For the measurement of the enzymatic activity of the NanoLuc® Luciferase, the Nano-Glo® Cephalofurimazine (CFz9) *in vivo* brain substrate (CS3553A03, Promega) was used. The CFz9 was thawed and resuspended in Tris buffer, pH 8.0, according to the manufacturer’s instructions. The syringe was filled with the substrate solution at a predefined dose of 1.3 µmol for all animals. Mice were placed on a Vetbed, manually restrained, and injected intraperitoneally with the compound. Following substrate administration, animals were anesthetized using 3.5% isoflurane in 100% O_2_ in an induction chamber for subsequent *in vivo* bioluminescence imaging.

### *In vivo* bioluminescence imaging

Bioluminescence imaging was performed 5 minutes after substrate injection. Once an adequate depth of anesthesia had been reached, mice were placed in ventral recumbency in the IVIS imaging chamber. Anesthesia was maintained during image acquisition with 2% isoflurane in 100% O_2_. The duration of the procedure was approximately 5–10 min per imaging time point. After imaging, animals were returned to their home cages and closely monitored until full recovery from anesthesia.

Photon emission was measured using the IVIS imaging system and expressed as photons/s/cm^2^. Average radiance was reported as photons/s/cm^2^/sr. Bioluminescence signals were quantified using the Living Image software (Living Image version 4.8.4, Revvity). All images included in each figure were opened simultaneously and displayed using a common radiance color scale. For quantification, a predefined rectangular region of interest (ROI) was placed over each mouse brain, and the average radiance within the ROI was determined. For background correction, the background radiance was measured and subtracted from the average radiance values obtained for each mouse prior to further analysis. For visualization purposes, the minimum and maximum values of the color scale were adjusted uniformly across the corresponding images without affecting quantitative measurements.

### Organ harvesting

Animals were humanely sacrificed at the end of the study by an overdose of pentobarbital.

Perfusion was performed transcardially with phosphate buffered saline solution followed by immediate removal of the brain for content and histological analysis.

### *In Situ* Hybridization (RNAscope) and Digital Imaging

Formalin-fixed paraffin-embedded (FFPE) mouse brain tissues were sectioned at a thickness of 5 µm. Automated *in situ* hybridization (ISH) was performed on a Leica Bond RX stainer using the RNAscope 2.5 LSx Reagent Kit – RED (Bio-Techne, #322150) in combination with the Bond Polymer Refine Red Detection kit (Leica Biosystems, #DS9390). Tissue sections were hybridized with the RNAscope probe targeting WPRE-O4-sense (Bio-Techne, #582699) according to the automated protocol. Following staining, whole-slide digital images were acquired at 40× magnification using a NanoZoomer S360 digital slide scanner.

Multi-omics staining was performed using the RNAscope™ Multiomics CORE Kit (Bio-Techne, #323465) in combination with multiplex immunohistochemistry (mIHC) using the Opal 3-Plex Anti-Rabbit Detection Kit (Akoya Biosciences/Quanterix, #NEL830001KT), the Opal 480 Reagent Pack (#FP1500001KT), and the Opal 620 Reagent Pack (#FP1495001KT). The established neural antibody panel targeted oligodendrocytes (Olig2, clone E6G6Q), microglia (Iba1, clone E4O4W), astrocytes (GFAP, clone E4L7M), and neurons (NeuN, clone D4D4O). Stained slide were scanned using PhenoImager HT 2.0 system.

### Statistics

Values from quantifications are shown as points representing measurements from individual mice. Statistical comparisons between multiple groups were performed by one-way analysis of variance (ANOVA), followed by Tukey’s post hoc test. Values were considered statistically significant when p < 0.05. Data plotting and statistical analysis were performed with GraphPad Prism Software version 10.

## Results

To design a luminescence-based antibody transcytosis reporter, we engineered a cell-surface fusion protein. Specifically, we anchored the large subunit of split luciferase (LgBiT)^22^ to the NCAM transmembrane domain to expose the reporter to the extracellular space. The NCAM domain has the advantage of being extracted and repurposed from the Neural cell adhesion molecule, a type I single-pass transmembrane protein, abundantly expressed in neurons^23^.

Selection was therefore based on translatability in neurons and monomeric expression of the transmembrane-bound expressed LgBit fusion. We fused mRuby3 or eGFP at the C-terminus to confirm expression of the protein via immunofluorescence (Figure 1A). We inserted the sequence of the reporter into an AAV vector under the human Synapsin promoter to restrict expression in neurons. We packaged the vector into the AAV PHP.eB capsid^24^ to enable brain expression of the reporter after intravenous administration. Using in situ hybridization (ISH) to detect the WPRE element we confirmed the broad expression across brain regions (Figure 1B). Using a MultiOmics detection system combining WPRE ISH and CNS cell-type specific IHC panel (GFAP, Olig2, NeuN and Iba1) we showed that the reporter is selectively expressed in neurons (Figure 1C). The luminescence signal from nanoluciferase did not change between 4 and 8 weeks after AAV injection (data not shown).

**Figure 1.**
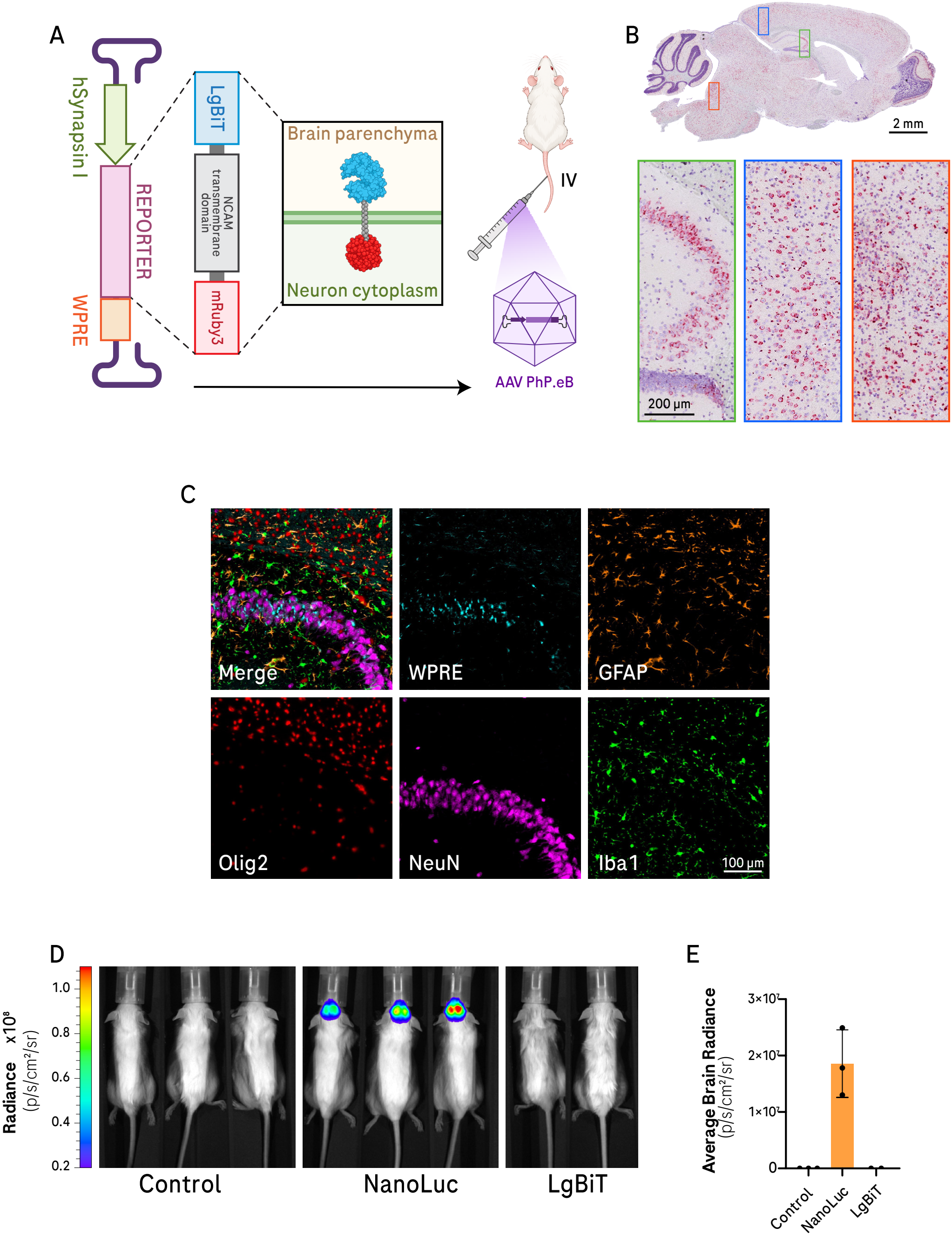
Expression of Brain TRAIL construct in mouse brains. **A**, Schematic of reporter assembly mouse transduction with AAV-PHP.eB. **B**, Sagittal section of mouse brain after in situ hybridization against WPRE (red) and hematoxylin stained nuclei (violet). Scale bar, 2 mm. Boxes show zoomed in regions in the cortex, hippocampus and midbrain. Scale bar, 200 μm. **C**, Representative fluorescence image showing the multiplex signal from cell-type specific markers and WPRE. Single color panels show the individual channels (GFAP, astrocytes; Olig2, oligodendrocytes; NeuN, neurons; Iba1, microglia). Scale bar 100 μm. **D**, Bioluminescence images of non-transduced mice (PBS), expressing NanoLuc, or LgBiT. **E**, Graph showing the average brain radiance from images in **D**. Each point represents individual mice and the error bar shows s.d.

To assess the assay window of this luminescence-based reporter, we compared the signal from the split luciferase fusion to a full luciferase expressed in BL6 albino mice. After i.p. injection of the brain-penetrant luciferase substrate CFz^25^, we did not detect any signal in mice expressing the split luciferase fusion, which were indistinguishable from non-transduced mice. In contrast, mice expressing the full luciferase fusion protein showed a luminescence signal that was three orders of magnitude higher. (Figure 1D, E). The expression specificity, together with the difference in signal between split and full luciferase, allowed us to use this fusion protein as a reporter system to evaluate antibody transport across the BBB.

To validate the approach for detecting antibody transport across the BBB, we used a monovalent antibody against murine transferrin receptor (TfR) that is known to undergo transcytosis to the brain (8D3)^15^. To detect the antibody, we fused the high-affinity split luciferase peptide (HiBiT)^22^, spaced by a GGSGG linker, to the C-terminus of the Fc-hole chain. Four weeks after transduction with the reporter fusion, we injected 8D3-HiBiT i.v. at escalating doses, from 1 to 15.65 mg/kg, and measured the luminescence signal 24 hours thereafter (Figure 2A). We observed a dose-dependent increase in luminescence between the three different doses (Figure 2B, C). At 1 mg/kg the signal was at the limit of detection and increased 2-fold and 3.5-fold at 8 mg/kg and 15.65 mg/kg, respectively (Figure 2C). For all subsequent experiments, we selected a dose of 15.65 mg/kg due to its signal-to-noise ratio. We also detected luminescence signal from the liver region (Figure 2A). This can be explained by “leakiness” of the synapsin promoter and the broad peripheral biodistribution of TfR antibodies^26^. These data demonstrate that 8D3-HiBit crosses the BBB, engages with the reporter in neurons and leads to a functional luciferase imaging readout.

**Figure 2.**
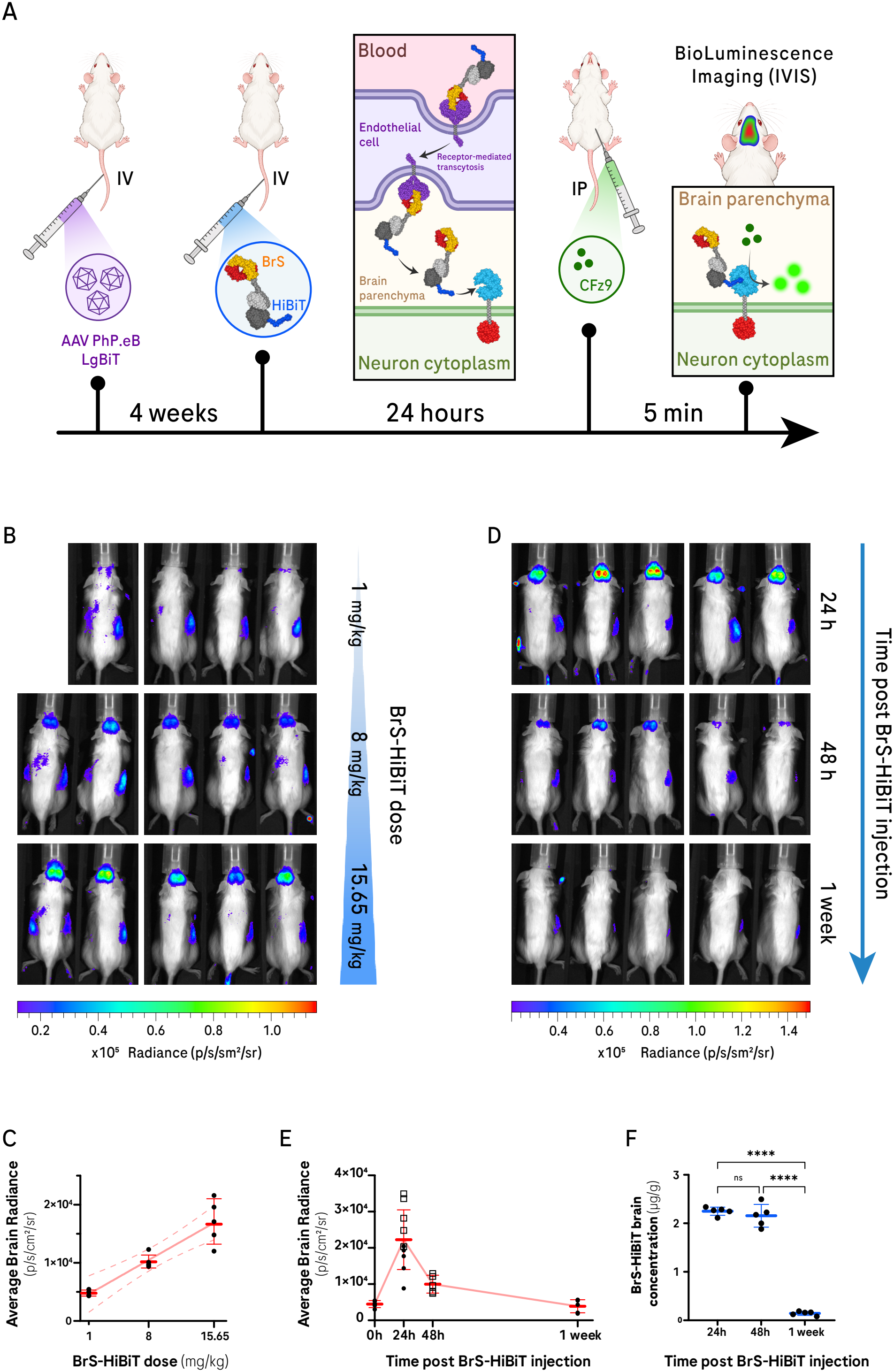
Brain TRAIL detects transcytosis of a TfR-based antibody shuttle. **A**, Schematic of experimental design to detect antibody transcytosis. **B**, Bioluminescence images of transduced mice after i.v. administration of 1, 8, or 15.65 mg/kg BrS-HiBiT for 24 hours. **C**, Graph showing the average brain radiance from images in **B**. Each point represents individual mice and error bars show s.d. The solid line is a linear fit from the three doses with the confidence interval shown as dotted lines. **D**, Bioluminescence images of transduced mice after i.v. administration of 15.65 mg/kg BrS-HiBiT for 24, 48 hours, or 1 week. **E**, Graph shows the average brain radiance from images in **D**. Each point represents individual mice and error bars show s.d. Different symbols correspond to animals from different cohorts. **F**, Graph showing the BrS-HiBiT concentration measured from whole-brain homogenates. Each point represents individual animals and error bars show s.d. ****p<0.0001; ns, not significant, from a one-way ANOVA followed by Tukey’s multiple comparisons tests.

Next, we performed longitudinal measurements to measure changes in antibody brain exposure. Previous studies showed that TfR-based antibody shuttles are eliminated from the brain by target-mediated disposition within several days^1,10^. Therefore, we measured reporter luminescence at 24 hours, 48 hours and a week after a single i.v. injection of 8D3-HiBiT (Figure 2D). Luminescence decreased after 48 hours and was not detectable after one week (Figure 2E). The decay in luminescence signal shows that the high affinity binding of HiBiT to LgBiT does not lead to shuttle accumulation in the brain. We confirmed the elimination of 8D3-HiBiT after one week by using a specific antibody ELISA from whole brain homogenates (Figure 2F). Strikingly, we observed a discrepancy between biochemical ELISA and Brain TRAIL readouts at an earlier time point. Forty-eight hours after a single i.v. dose, ELISA levels from whole-brain homogenates had not decayed, while the Brain TRAIL signal was 50% lower. This could arise from the different readouts of each assay. While ELISA detects total bulk antibodies, including internalized conjugates no longer capable of target engagement, Brain TRAIL exclusively detects antibodies accessible to the extracellular brain parenchyma.

Next, we applied Brain TRAIL to investigate the transport of shuttles targeting alternative receptors. We first evaluated a CD98hc-shuttle due to its reported prolonged brain retention *in vivo*^9,10^. As a negative control we used a non-targeting antibody that does not undergo transcytosis across the BBB. CD98hc-HiBiT showed 7.2-fold higher luminescence compared to the non-targeting control 24 hours after i.v. administration (Figure 3A, B). After a week, the signal from CD98hc-HiBiT remained above the control’s baseline (Figure 3A, C). Therefore,

**Figure 3.**
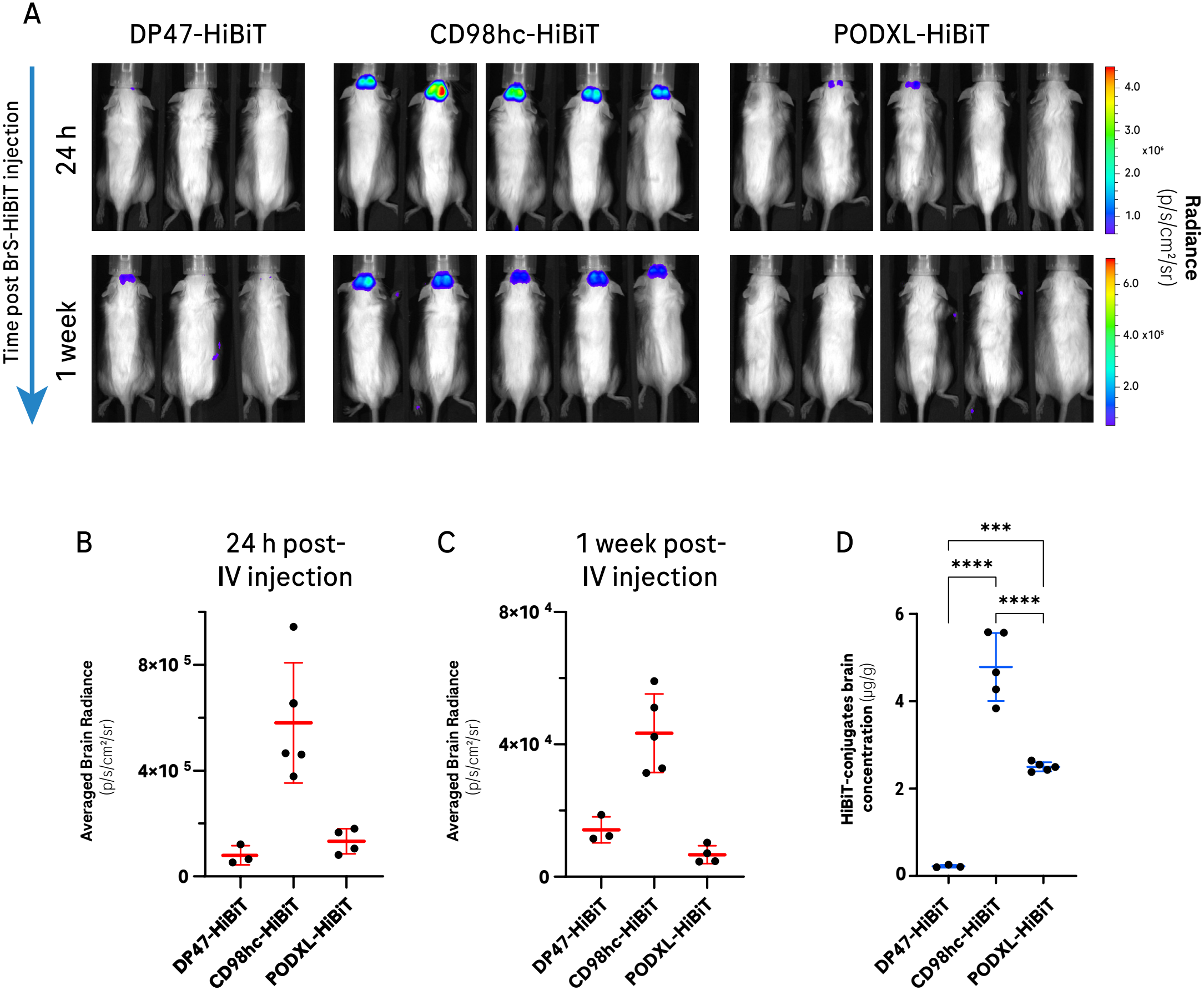
Brain TRAIL identifies and de-selects shuttle candidates. **A**, Bioluminescence images of transduced mice after i.v. administration of 15.65 mg/kg of a non-targeting antibody, CD98hc-HiBiT, or PODXL-HiBiT for 24 hours or 1 week. **B-C**, Graphs showing the average brain radiance from images in **A** after 24 hours (**B**) or 1 week (**C**). Each point represents individual mice and error bars show s.d. **D**, Graph showing the concentration of Antibody-HiBiT conjugates measured from whole-brain homogenates. Each point represents individual animals and error bars show s.d. ***p = 0.0002; ****p<0.0001 from a one-way ANOVA followed by Tukey’s multiple comparisons tests.

Brain TRAIL confirms the prolonged brain residence of CD98hc-based shuttles and further demonstrates that they remain accessible to the extracellular brain parenchyma.

Finally, we investigated transport via PODXL, an emerging candidate from proteomic studies that lacked *in vivo* validation^27^. Bulk tissue analysis with ELISA showed that PODXL-HiBiT reached an 11-fold higher concentration compared to the non-targeting antibody control (Figure 3D). This result would support the use of PODXL as a protein shuttle for brain delivery.

However, Brain TRAIL showed that the signal from PODXL-HiBiT was indistinguishable from the non-targeting control antibody (Figure 3A-C). Therefore, PODXL-HiBit does not reach the brain parenchyma and is likely trapped in the vasculature. By successfully differentiating transcytosis and brain parenchyma exposure from vascular trapping, our data shows that Brain TRAIL is a non-invasive method for *in vivo* validation of novel BBB shuttle candidates.

## Discussion

Here we describe Brain TRAIL, a non-invasive method to accelerate the *in vivo* profiling of protein delivery shuttles. Previous work to identify and validate novel shuttles used terminal *in vivo* studies and confirmed brain exposure with a combination of analytical and imaging readouts^11,15,28^. By using a split luciferase reporter selectively expressed in neurons, Brain TRAIL enables rapid, specific and longitudinal confirmation of antibody transcytosis into the brain parenchyma.

Traditional pharmacokinetic profiling of BBB shuttles requires large animal cohorts euthanized at multiple time points to generate a time-course via brain homogenate ELISA^1,15^. In contrast, Brain TRAIL substantially reduces the number of animals for shuttle characterization by enabling longitudinal measurements and is thus aligned with 3R (Replacement, Reduction, Refinement) principles^29^. We demonstrated the value of this longitudinal profiling by evaluating a CD98hc shuttle, successfully confirming its previously reported prolonged brain half-life with half the number of animals^10^.

The ability to detect shuttles that remain available in the extracellular space is crucial for identifying viable shuttle candidates. For CD98hc, our data demonstrate that shuttles remaining for up to a week in the brain are still accessible to the extracellular parenchymal space, further supporting the use of this shuttle to target soluble proteins^30^. Conversely, the assay readily filters out false positives arising from vascular trapping. We analyzed PODXL based on tissue expression data^27^. Bulk analysis by ELISA detected brain accumulation, thus identifying this protein as a shuttle receptor. However, Brain TRAIL confirmed PODXL is a false positive that never reaches the brain parenchyma. Our results thus confirm previous *in vitro* data showing that PODXL does not undergo transcytosis across a brain endothelial monolayer^31^.

Despite its advantages, we acknowledge several limitations of the Brain TRAIL approach. First, luminescence intensity cannot substitute quantitative pharmacokinetic measurements. We position it as an advanced early screening method to advance validated candidates to further profiling by quantitative analytical readouts. Second, the assay currently relies on the homogeneous transduction of neurons via the AAV PHP.eB capsid. Transduction efficiency can vary between strains, disease models and individual animals, introducing assay variability. This can be overcome by genetically engineering a transgenic mouse model that expresses the luminescence reporter from a safe genomic locus. Finally, the method requires the conjugation of an 11 amino acid peptide to all test items, which has the potential to alter its biophysical properties and its pharmacokinetic profile.

The modular design of Brain TRAIL can expand its applications. While the current system uses the human Synapsin promoter to restrict reporter expression pan-neuronal, substituting this with other cell-type specific promoters (e.g. Astrocytic, neo-cortical sub-class specific, motor neurons, Striatal neurons), could enable cell-specific targeting assays to confirm that a therapeutic payload reaches its intended cellular population. Furthermore, because the HiBiT peptide is easily conjugated to various molecular formats, Brain TRAIL can be expanded beyond monoclonal antibodies to evaluate transcytosis of other modalities, for example oligonucleotide conjugates^32^.

## Conclusion

Brain TRAIL is a non-invasive luminescence-based method to rapidly identify antibody transport across the BBB. We highlight its application to identify shuttles with prolonged residence time in the brain (CD98) and to deselect candidates that do not reach the brain parenchyma (PODXL). Implementing this *in vivo* assay will help identify new receptors or antibody attributes to deliver therapeutics across the BBB.

## Availability of data and materials

Requests for data or reagents generated during the current study should be addressed to.

## Abbreviations

AAALACi: Association for Assessment and Accreditation of Laboratory Animal Care International
BBB: Blood-Brain Barrier
BiT: Binary Technology
Brain TRAIL: Brain Transcytosis Reporter Assay via In vivo Luminescence
CFz: Cephalofurimazine
CNS: Central Nervous System
CRL-I: Charles River Laboratories
eGFP: Enhanced Green Fluorescent Protein
ELISA: Enzyme-Linked Immunosorbent Assay
FFPE: Formalin-Fixed Paraffin-Embedded
GFAP: Glial Fibrillary Acidic Protein
HiBiT: High-affinity BiT
Iba1: Ionized Calcium-Binding Adaptor Molecule 1
ISH: In Situ Hybridization
LgBiT: Large BiT
mIHC: Multiplex Immunohistochemistry
NanoLuc: Nanoluciferase
NCAM: Neural Cell Adhesion Molecule
NeuN: Neuronal Nuclear Antigen
PODXL: Podocalyxin
TfR: Transferrin Receptor
WPRE: Woodchuck Hepatitis Virus Post-Transcriptional Regulatory Element

## Acknowledgements

We thank Mirjam De Carvalho and Nicolas Receveur for their technical excellence and support in conducting animal experiments.

## Author contributions

V.K.-J. designed and performed in vivo experiments, analyzed data, and wrote the manuscript.

A.R. performed experiments, analyzed data, and prepared figures. S.B. performed experiments.

J.M. performed histology experiments. J.N. designed and prepared antibody reagents. C.M. designed and prepared AAV reagents. C.M., M.B.O., and R.V. conceived and directed the study. R.V. wrote the manuscript. All authors read and approved the final manuscript.

